# Enhancing influenza vaccine-specific T-cell responses in aged mice with the immunostimulatory cationic lipid R-DOTAP

**DOI:** 10.64898/2026.12.23.776397

**Authors:** Martin R Ward, Jerold G Woodward, Siva K Gandhapudi

## Abstract

Protein-based seasonal influenza vaccines have an excellent safety profile and induce protective neutralizing antibodies to relevant viral strains included in the vaccine. However, the effectiveness of these seasonal vaccines varies from year to year because of limited cross-reactivity to drifted variants, viral strain mismatch, poor induction of T cell-mediated immune responses, and recipients’ immune status. Vaccine technologies that elicit strong T cell responses can improve cross-reactivity and protect against escape variants. Although vaccine adjuvants can improve T cell responses to vaccine antigens, current adjuvants approved for seasonal influenza vaccines weakly induce cytotoxic T cell responses. In this study, we evaluated whether the immune-stimulatory cationic lipid R-enantiomer of 1,2-dioleoyl-3-trimethylammonium-propane (R-DOTAP) can enhance CD8 T cell responses elicited by commercial seasonal influenza vaccines. We found that formulating influenza vaccines with R-DOTAP significantly increased CD8 and CD4 T cell-mediated immunity to all influenza antigens tested. Interestingly, T cell responses were enhanced in both young and aged animals and were stronger than those induced by Fluad, an MF59-adjuvanted influenza vaccine recommended for older adults. We found that R-DOTAP efficiently primed naïve T cells and boosted pre-existing memory. The effects of the MF59 adjuvant were seen mainly during the boosting stage and not during the T cell priming stage. Furthermore, R-DOTAP-adjuvanted vaccines induced a Th1-skewed T cell response, whereas MF59-adjuvanted vaccines generated a Th2-skewed response. Collectively, this study shows that adjuvants suitable for protein subunit vaccines differ in their ability to prime naïve T cells, and that this choice can significantly affect protection in naïve hosts, with implications for protection against pandemic influenza viruses.

## Introduction

Respiratory viral infections pose a significant public health concern, particularly in vulnerable populations, including young, aged (>65 years), and immunocompromised individuals. Influenza, respiratory syncytial virus (RSV), and beta coronaviruses (SARS-CoV-2) are the top three respiratory viruses that persist seasonally in the human population and cause significant mortality, morbidity, and financial burden. These RNA viruses undergo constant mutations, leading to antigen drift/shift variants that evade immune responses established by ancestral strains. Therefore, to protect against these diseases, vaccines need constant updates to antigen composition, and their effectiveness in providing protection varies widely due to constantly evolving variants and quickly waning immune responses[1–4]. Thus, vaccine technologies that can overcome or circumvent these barriers are needed to protect vulnerable populations and prevent potential pandemics.

The effectiveness of current seasonal influenza vaccines varies from year to year, with estimated effectiveness hovering around 50% [5]. Virus surveillance accuracy, antigenic drift, emergence of new strains, and host factors such as age and immune status influence the overall effectiveness of seasonal Influenza vaccines [6–8]. The Global Influenza Surveillance and Response System (GIRS), established by the World Health Organization (WHO), regularly monitors circulating influenza viruses and makes recommendations on target viral strains for vaccine manufacturing. Influenza vaccines are formulated annually to match the recommended influenza strains in the region and contain antigens derived from the recommended IAV H1N1, H3N2, and Influenza B strains. Inaccuracies in viral strain prediction, manufacturing-related complexities, and strain antigenic drift can significantly affect vaccine effectiveness each season [1]. Age is also a significant risk factor in influenza-mediated pathology. Several studies show that young children (< 2 years) and older adults (>65 years) are more vulnerable to influenza than other age groups. Compounding this, vaccines generally have lower efficacy in older adults than in the general population [9, 10]. Older adults’ susceptibility to influenza mainly stems from immunosenescence [11], an age-related decline in immune responses. To address these uncertainties, strategies to develop influenza vaccines with broad cross-reactivity are being investigated [12]. Some of those strategies include the use of antigens from multiple subtypes to increase coverage[13], targeting multiple antigens[8, 14], use of chimeric proteins containing stem and stalk HA from different subtypes, use of computationally optimized broadly cross-reactive antigenic sequences comprising multiple serologic epitopes from historic drift variants in the hemagglutinin or neuraminidase[15, 16], and use of adjuvants to promote T cell-mediated immunity[17–21].

Vaccines against Influenza can provide protection in two ways; they can induce neutralizing antibodies that block viral entry into cells, and they can induce cytotoxic T cells (CTLs) to kill virus-infected cells, thus containing the infection and significantly reducing disease pathology. Protective efficacy of neutralizing antibodies drastically falls when the virus mutates antibody-binding sites or when the antibody titers generated by the vaccine are not durable [3]. In contrast, vaccine-specific T cells recognize linear epitopes on antigens not restricted to the viral envelope and are less affected by viral antigen drift and shift. Ample evidence shows that cytotoxic T cell-mediated immune responses play a crucial role in preventing serious disease [7, 8] by rapidly killing infected cells and quickly resolving infections. Furthermore, because they recognize linear amino acid sequences, they are less affected by viral mutations that escape antibody binding and can protect against serologically distinct influenza strains [7, 9]. Also, multiple CTLs generated against different epitopes in the antigen collectively overcome antigenic drift and enhance vaccine effectiveness in rapidly clearing infected cells [22–24]. Furthermore, T cell memory to viral antigens lasts longer in the absence of subsequent infections [25, 26]. Vaccines that can safely induce both T-cell and antibody-mediated immunity can improve influenza vaccine effectiveness.

In earlier studies, we and others have shown that protein antigens formulated with a synthetic cationic lipid, the R-enantiomer of 1,2-dioleoyl-3-trimethylammonium-propane (R-DOTAP), induced robust vaccine-specific T-cell and neutralizing antibody responses and protected mice against influenza challenge [17–19, 21]. Furthermore, we showed that R-DOTAP-adjuvanted vaccines elicited stronger T-cell responses than squalene-based adjuvants[17, 19, 21]. Positively charged R-DOTAP nanoparticles efficiently transport antigens and have immunostimulatory properties, including induction of type I interferon and facilitation of dendritic cell processing and antigen cross-presentation, leading to potent stimulation of antigen-specific CD8+ T cells in vivo[27].

Current non-adjuvanted influenza vaccines approved for human use in the United States of America have an excellent safety profile and efficiently induce neutralizing antibody responses. However, they poorly activate robust T-cell responses. In this study, we evaluated whether mixing seasonal influenza vaccines with R-DOTAP nanoparticles can enhance T-cell responses elicited by licensed, non-adjuvanted seasonal influenza vaccines. We observed that Fluzone or Flublok protein vaccines formulated with R-DOTAP nanoparticles significantly enhanced T-cell responses in naïve mice. Moreover, R-DOTAP-adjuvanted vaccines induced strong T-cell responses in aged mice compared to the MF59-adjuvanted Fluad vaccine recommended for individuals older than 65. R-DOTAP nanoparticles are stable, can be stockpiled independently of antigen, and can be mixed with protein antigen without extensive formulation. Their ability to induce strong T cell priming in naïve hosts and their flexibility to enable rapid development of protein-based vaccines can be valuable for protecting against viruses with pandemic potential.

## Materials and Methods

### Animals and ethics statement

Young C57BL/6J mice (RRID: IMSR_JAX:000664) (B6 mice), BALB/cJ mice (RRID: IMSR_JAX:000651), and IFNAR^-/-^ breeder mice (RRID: 032045-JAX) were obtained from Jackson Laboratory (Bar Harbor, ME) or the National Institute on Aging (Bethesda, MD). Young mice were 8-20 weeks old, and aged mice were 85-120 weeks old at the start of the study. All animals were housed under specific pathogen-free conditions at the Division of Laboratory Animal Resources (DLAR) at the University of Kentucky Medical Center. All animal experiments followed AAALAC International, the Animal Welfare Act, and PHS guidelines and were reviewed and approved by the University of Kentucky (2024-4531,2019-3226).

### Reagents

cGMP-grade R-DOTAP (1,2-dioleoyl-3-trimethylammonium-propane) liposomal nanoparticles were prepared according to previously described protocols[17] and provided by PDS Biotechnology (Princeton, NJ, USA). Clinical-grade Influenza vaccines Quadrivalent Fluzone® high dose (season 2022-23), Trivalent Fluzone® high dose (season 2024-2025), Quadrivalent Flublok® (season 2022-23), and Trivalent Flublok® (season 2024-25) produced by Sanofi Pasteur (Swiftwater, PA, USA) and Quadrivalent Fluad® (season 22-23), and trivalent Fluad® (2024-25) produced by CSL Seqirus Inc. (Holy Springs, NC, USA) were obtained through the University of Kentucky Division of Laboratory Animal Resources (DLAR). Vaccines were stored at 4°C until use, either for administration or for formulation with R-DOTAP nanoparticles. For cell cultures and activation, the cell culture media (cRPMI) were prepared by supplementing RPMI1640 media (Gibco, Cat# 72400) with 10% FBS (Avantor-VWR, Cat# 97068), 1 mM sodium pyruvate (Gibco, Cat# 11360), 1× MEM nonessential amino acids (Gibco, Cat# 11140), 50 μM 2-ME (Gibco, Cat# 31350), 1 mM L-glutamine /100 U/ml penicillin/100 U/ml streptomycin (Gibco, Cat#10378-016). Research-grade recombinant proteins: Influenza A H1N1 (A/PR/8/34/Mount Sinai), Nucleoprotein (NP) (Cat# 11678-V03), Influenza A H1N1 hemagglutinins (A/Wisconsin/588/2017/A/Victoria/2570/2019) (Vict/Wis 2019) (cat# (0787-V08H), and Influenza A H3N2 hemagglutinins (A/Massachusetts/18/2022) (MassH3N2) (Cat# 40992-V08H), were obtained from Sino Biologicals (Paoli, PA, USA). Research-grade synthetic peptide antigens: influenza NP311-325 (QVYSLIRPNENPAHK), influenza NP366-374 (ASNENMETM), and PepMix™ overlapping peptide pools encoding influenza hemagglutinins IA/ HA/H1N1/Victoria/2019 (Vic/19) (cat# PM-INFA-HAVIC19-1), IA/HA/H3N2/Darwin/2021 (Dar/21) (cat#PM-INFA-HADAR21-2), IAB/HA/H0N0/Phuket/2013 (Phu/2013), or INFB/HA/H0N0/Austria/2021(Aus/21) (cat# PM-INFB-HAAUT21-1) were synthesized and purified to >95% purity by JPT Peptide Technologies (Berlin, Germany). Fluorochrome-conjugated mouse monoclonal anti-mouse TCR-β (Clone: H57-597), CD3 (Clone: 145-2C11), CD4 (Clone: RM4-5), CD8a (Clone: 53-6.7), CD44 (clone: IM7), CD62L (clone: MED-14), IFNγ (Clone: XMG1.2), TNFα (Clone: MP6-XT22), IL-17a (clone: TC11-18H10.1) and IL-2 (Clone: JES6.5H4), were purchased from BD Bioscience (Milpitas, CA, USA) or BioLegend, (San Diego, CA, USA).

### Preparation of Vaccine Formulations and Mouse Vaccinations

All vaccine formulations were prepared in 0.5 mL volumes, containing 60-75 μg of total protein antigen and 0 -1500 μg of R-DOTAP nanoparticles in a 280 mM sucrose/water buffer. For making R-DOTAP-based vaccine formulations, R-DOTAP nanoparticles (4-6mg/ml) in 280 mM sucrose buffer were mixed 1:1 with indicated concentrations of protein antigens from commercial vaccines (Fluzone HD® or Flublok®) and recombinant nucleoprotein derived from the A/Puerto Rico/8/1934 H1N1 (PR8) strain, all resuspended in 280 mM sucrose buffer. Formulation FLZ.R-DOTAP is prepared by mixing 500-1500 μg of R-DOTAP nanoparticles in a 280 mM sucrose/water buffer and 60 μg of total protein from quadrivalent Fluzone HD® (season 2022-23) (FLZ) vaccine. Formulation FLB.R-DOTAP is prepared by mixing 500-1500 μg of R-DOTAP nanoparticles in a 280 mM sucrose/water buffer and 60 μg of total protein from quadrivalent Flublok® (season 2022-23) (FLB). MF59® adjuvanted quadrivalent Fluad® (FLD) (season 22-23) vaccine was used without modification and contained 60 μg of total antigen formulated with the MF59® adjuvant system. FZN.R-DOTAP is prepared by mixing 1500 μg of R-DOTAP nanoparticles in a 280 mM sucrose/water buffer, 45 μg of total protein from the trivalent Fluzone HD® (season 2024-25) vaccine, and 30 μg of recombinant NP derived from PR8. FBN.R-DOTAP is prepared by mixing 1500 μg of R-DOTAP nanoparticles in a 280 mM sucrose/water buffer, 45 μg of total protein from the trivalent Flublok® (season 2024-25) vaccine, and 30 μg of recombinant NP derived from PR8. The FZN formulation was prepared by mixing 45 μg of trivalent Fluzone HD® (season 2024-25) and 30 μg of recombinant NP derived from PR8 in 280 mM sucrose buffer. The FBN formulation was prepared by mixing 45 μg of trivalent Flublok® (season 2024-25) and 30 μg of recombinant NP derived from PR8 in 280 mM sucrose buffer. FDN formulation containing 75 μg of antigen was prepared by spiking the trivalent Fluad® (season 24-25) vaccine with 30 μg of recombinant NP derived from PR8.

### Mouse Vaccination and Viral Infections

All animals were anesthetized with isoflurane prior to vaccination or viral infection. To generate pre-immune mice, B6 mice were intranasally infected with the mouse-adapted influenza A/Puerto Rico/8/34 (H1N1), 10 PFU virus (BEI Resources) delivered in 10 µl PBS (Gibco, Cat# 14190). For vaccine administration, we shaved and cleaned the injection site with 70% ethanol, then injected a 50 μl dose intramuscularly into the thigh muscle of the hind limbs.

### Tissue processing

Aseptically harvested spleens were crushed in 5 mL of HBSS (Gibco, Cat# 24020) using a stomacher™ bag (Fisher Scientific, Cat# 142582001), then red blood cells were lysed with ACK cell lysis buffer (Quality Biological, Cat# 118-156-101). Single-cell suspensions were washed, resuspended in cell culture medium, and filtered through a 40 µm cell strainer (Corning, Glendale, AZ, USA). Filtered cells were used immediately for downstream assays or cryopreserved in liquid nitrogen until use. Blood (50-100µl) from animals at the indicated times was collected using cheek bleed or terminal heart puncture procedure into BD Microtainer ® serum separators (BD and Company, Franklin Lakes, NJ, USA) and processed to isolate serum samples. Serum samples were stored at -80 °C until analysis.

### Vaccine-specific T cell response measurements

Vaccine-specific T cell responses in animals were measured using the Enzyme-Linked ImmunoSpot (ELISPOT) assay or intracellular cytokine staining (ICS) assay. For the ELISPOT assay, fresh or thawed spleen cells resuspended at 2-5×10^5^ cells/well in 0.2 mL of cRPMI medium were stimulated for 18-24 hr at 37°C with indicated T cell epitope peptides or recombinant proteins, or no peptides (control), in a 96-well plate pre-coated with the mouse IFNγ capture antibody (Mabtech, Inc, Cincinnati, Ohio, USA). After stimulation, wells were washed with PBS and incubated with a biotin-conjugated anti-IFNγ antibody, followed by streptavidin-HRP. To visualize antigen-specific IFNγ-producing cells, wells were incubated for 6 minutes with TMB substrate, washed with water, and air-dried. Spots were scanned and counted using CTL ImmunoSpot Analyzer and ImmunoSpot Ver. 6 software (Cellular Technology Limited, Cleveland, Ohio, USA). For the ICS assay, thawed spleen cells were stimulated for 2 hr at 37 °C in cRPMI media supplemented with an antigen cocktail containing recombinant proteins from Fluzone, nucleoprotein, CD4 (NP311-325) and CD8 (NP366-374) T cell epitopes from nucleoprotein. Then, cultures were supplemented with protein-trafficking inhibitors, monensin (BioLegend, Cat# 420701) and Brefeldin A (BioLegend, Cat# 420601), and cultured for an additional 6-8 hr to allow cytokine accumulation. The cells were then washed with FACS staining buffer (2% FBS, 0.01% NaN3, and 0.5 mM EDTA in PBS buffer) and resuspended in FC-block containing anti-mouse CD16/CD32 antibodies (BioLegend, Cat# 101302). Without washing, cells were stained for 1 hr at 4 °C with a surface antibody cocktail containing a live/dead stain. For intracellular staining, cells were washed twice with PBS, fixed and permeabilized using Cytofast/fix-perm buffers (BioLegend, Cat# 426803), and then stained with an intracellular antibody cocktail overnight at 4 °C. Cells were then washed, and data were acquired on a 5-laser Cytek Aurora (Cytek, Bethesda, MD, USA) and analyzed using FlowJo software (ver 10.9) (BD Bioscience, Ashland, OR, USA).

### Enzyme-Linked Immunosorbent Assay (ELISA)

To measure antibody titers, 96-well plates (Immulon 4HBX; ThermoFisher Scientific, Cat# 3855) were coated overnight at 4 °C with 50 µl/well of protein antigen at 2 µg/ml. After antigen coating, the wells were blocked for 1-2 hr at room temperature with 200 µl/well of PBS-T buffer containing 3% non-fat dry milk (American Bio, Cat# AB10109) and 0.1% Tween-20 (Sigma-Aldrich, Cat# P2287). Following blocking, the buffer was replaced with serum samples diluted in PBS-T buffer containing 1% non-fat dry milk. After 2 hr of incubation at R.T., the serum was removed, and the wells were washed four times with PBS-T buffer. For detecting protein antibodies, wells were incubated for 1 hr with 100 µl of PBS-T buffer containing 1% non-fat dry milk and HRP-conjugated anti-mouse IgG (1:5000) (Jackson Immuno Research, Cat#115-035-003). Wells were then washed 4 times, and 100 µl of 1-Step Ultra TMB chromogenic substrate (Thermo Scientific, Cat# 34028) was added to each well. After 10 minutes of incubation, the reaction was stopped by adding 50µl of 3 M HCl (Fisher Scientific, Cat#S25856), and absorbance was measured at 450nm (OD450) for TMB substrate using a SpectraMax M5 (Molecular Devices, San Jose, CA, USA) or Cytation 5 (Agilent, Santa Clara, CA, USA) microplate reader.

### Physical Characterization of Vaccine Formulations

To assess R-DOTAP interaction with protein antigens, varied concentrations of hemagglutinin antigens in Fluzone were diluted in 280 mM sucrose and mixed with 1:1 lipid nanoparticles at varied concentrations and incubated for 10 min at room temperature to facilitate interactions. Following this step, the mixture (0.2 ml) was filtered through 300K Nanosep filters (Pall Corp., Cat# OD300C35) to trap lipid nanoparticles and proteins bound to them. The filtrates were collected and mixed 1:10 with PBS, and 100µl of the mixture was used to coat 96-well plates (Immulon 4HBX; ThermoFisher Scientific) overnight at 4 °C. After antigen coating, the wells were blocked for 1-2 hr at room temperature with 200 µl/well of PBS-T buffer containing 3% non-fat dry milk and 0.1% Tween-20. Following blocking, the buffer was replaced with pooled serum (1:3000) from Fluzone-vaccinated mice, diluted in PBS-T buffer containing 1% non-fat dry milk, to detect antigen bound to the plate. After 2 hr of incubation at R.T., the serum was removed, and the wells were washed four times with PBS-T buffer. For detecting protein-bound antibodies, wells were incubated for 1 hr with 100 µl of PBS-T buffer containing 1% non-fat dry milk and HRP-conjugated anti-mouse IgG (1:3000) (cat#115-035-003, Jackson ImmunoResearch). Wells were then washed 4 times, and 100 µl of 1-Step Ultra TMB chromogenic substrate was added to each well. After 10 minutes of incubation, the reaction was stopped by adding 50µl of 3M HCL, and absorbance was measured at 450nm (OD450) for TMB substrate using a spectraMax M5 reader.

### Statistical analysis

We performed statistical analyses using GraphPad Prism software (version 10). For each study, we performed the statistical tests and p-value comparisons as detailed in the figure legends.

## RESULTS

### R-DOTAP-adjuvanted influenza vaccines induce robust T cell responses in naïve young and aged mice

To test vaccine-specific T cell responses elicited by R-DOTAP-adjuvanted Fluzone and/or Flublok, we formulated two prototype vaccines containing different concentrations of R-DOTAP nanoparticles, as detailed in the methods section. We then immunized groups of naive BALB/cJ mice with a prime dose on day 0 and a booster on day 28 and waited for up to 120 days to establish T-cell memory. After 120 days, we administered a second booster to each mouse and measured vaccine-specific T-cell recall responses 7 days after the second booster using an interferon-γ ELISPOT assay. Mice immunized with unadjuvanted protein vaccines, Fluzone or Flublok, elicited very weak T-cell responses even after two booster doses (Fig. 1A-1B). In contrast, mice immunized with R-DOTAP-adjuvanted Fluzone or Flublok showed a significant increase in vaccine-specific T-cell numbers in the spleen. All doses of R-DOTAP nanoparticles tested in this study significantly enhanced T-cell responses compared with the unadjuvanted groups. We also compared these responses with those induced by an MF59-adjuvanted influenza vaccine, Fluad, which the FDA recommends for adults aged 65 and older. Compared with T cell responses elicited by the Fluad vaccine in young mice, R-DOTAP-adjuvanted vaccines generated significantly higher numbers of vaccine-specific T cells in the spleen, indicating that R-DOTAP is superior to the MF59 adjuvant in eliciting vaccine-specific T cell responses. To assess how R-DOTAP-adjuvanted vaccines perform in older mice, we immunized aged (>85 weeks) naïve BALB/cJ mice using a similar vaccine schedule and assessed T cell responses after the second booster (Fig. 1C). Overall, T cell responses in aged mice were smaller than those induced by vaccines in young mice. Moreover, T cell responses were not significantly enhanced in the Fluad-vaccinated group compared with the unadjuvanted Fluzone group. In contrast, animals vaccinated with R-DOTAP-adjuvanted Fluzone showed significantly enhanced splenic T cell responses compared with the Fluad- or Fluzone-vaccinated groups. Although overall vaccine-specific T cells in the spleen were lower in aged mice, the fold enhancement of R-DOTAP compared with the Fluad or unadjuvanted groups was similar to that in young mice.

**Figure 1:**
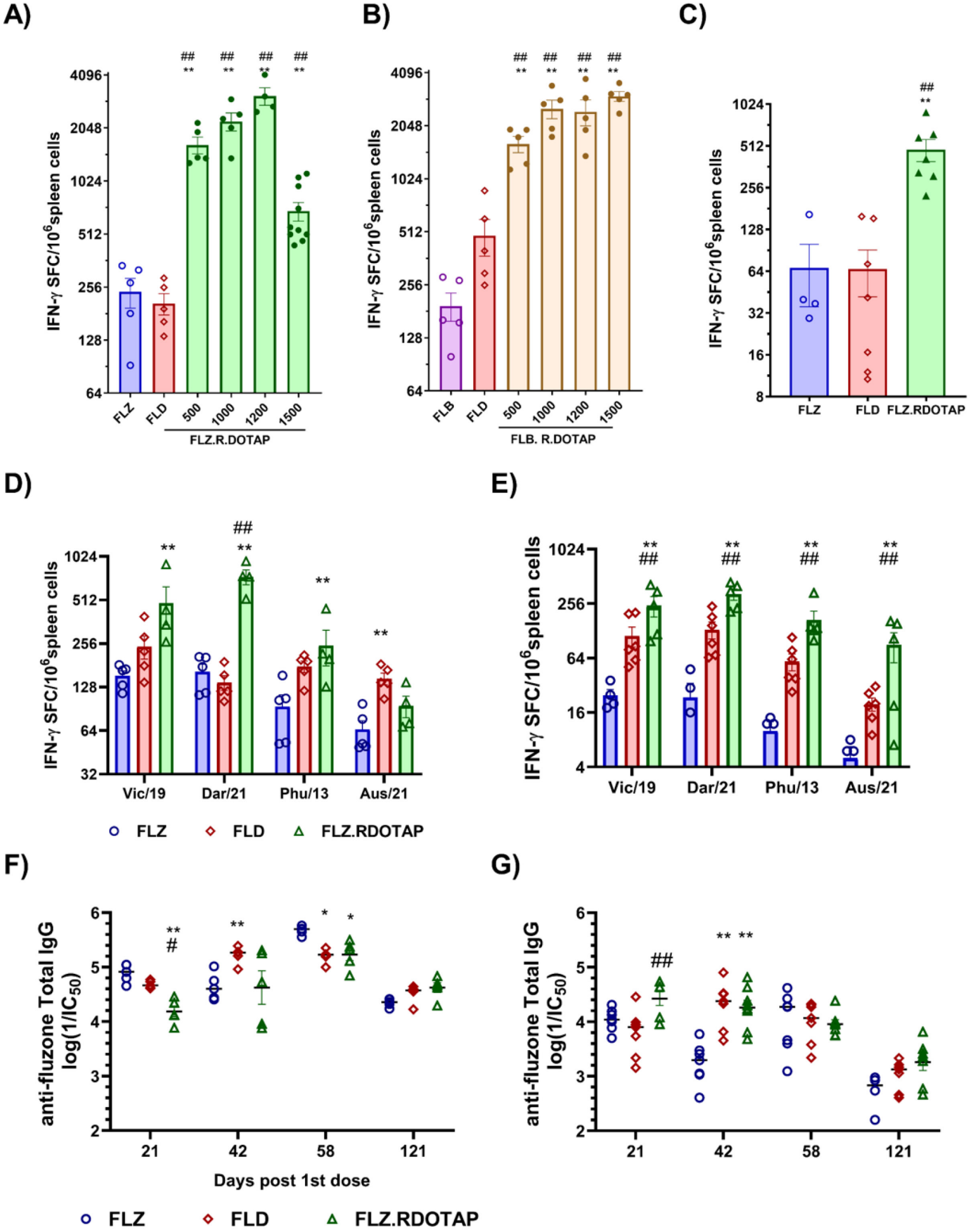
Influenza vaccine-specific responses in young and aged mice. Groups of young (A, B, D, F) or aged (C, E, G) BALB/CJ mice (n=5-10) were vaccinated intramuscularly (50μl/dose) with the indicated vaccine formulations on day 0, day 28, and day 121. To measure vaccine-specific T cell memory responses, splenocytes isolated 7 days after the final boost were stimulated for 18-24 hr with protein antigens (5μg/ml) in the Fluzone vaccine (season 22-23) (A&C) or protein antigens (5μg/ml) in the Flublok vaccine (season 22-23) (B) or with overlapping peptides (1μg/ml) encoding hemagglutinin antigens from Victoria/2019, Darwin/2021, Phuket/2013, or Austria/2021 (D-E) and IFNγ producing cells in each well, represented as spot forming cells (SFC) (A-E), measured using ELISPOT Assay. To measure vaccine-specific antibody titers, expressed as 1/IC50 titers (F-G), serum was collected on the indicated days after the first dose and assayed by ELISA for total IgG specific to hemagglutinins in the Fluzone vaccine (F-G). The data represent multiple repeated experiments with similar results. Statistical significance between groups was assessed using the Kruskal-Wallis test and uncorrected Dunn’s test to compare groups (A-E), or two-way ANOVA and Tukey’s multiple comparison tests. (** p<0.001; * p<0.05 indicate statistically significant differences compared to the unadjuvanted FLZ or FLB groups. ## p<0.001, # p<0.05 represent statistically significant differences compared to Fluad.

The seasonal 2022-23 influenza vaccines, Fluzone and Fluad, are quadrivalent vaccines containing hemagglutinin antigens from A/Victoria/2570/2019 IVR-215 (H1N1), A/Darwin/9/2021 SAN-010 (H3N2), B/Phuket/3073/2013 (influenza B Yamagata lineage), and B/Austria/1359417/2021 (Influenza B Victoria lineage). To further assess T-cell responses to each vaccine antigen, we stimulated spleen cells with individual recombinant HA proteins and measured IFN-gamma production by ELISPOT. We observed T cell responses to all vaccine HA antigens in both young (Fig. 1D) and aged (Fig. 1E) mice. T cell responses induced by R-DOTAP-adjuvanted vaccines were higher than those induced by Fluzone or Fluad for each individual HA antigen. We then assessed the vaccine’s ability to induce an antibody response by measuring total IgG titers specific to the vaccine antigens. In young mice (Fig. 1F), both adjuvanted and non-adjuvanted vaccines induced robust vaccine-specific antibodies after a single dose (day 21); these levels increased after a booster dose and remained high at all measured time points. Although we observed slight differences among groups at certain time points, the general trend indicated comparable antibody responses to the vaccine antigen across all groups. In aged mice (Fig. 1G), we observed a trend similar to that in young mice, with lower antibody titers at each time point. These data collectively demonstrate that R-DOTAP-adjuvanted vaccines can generate superior T-cell memory responses in both young and aged animals compared with MF59-adjuvanted vaccines, without compromising antibody-mediated immune responses.

While T cell responses to the HA proteins present in Fluzone or Flublok are encouraging, eliciting T cell responses to conserved internal viral antigens holds the promise of generating more broadly cross-reactive responses to drift variants. To further determine whether the effector T cell stimulatory properties of R-DOTAP could be leveraged to include conserved antigens, we prepared Fluzone, Flublok, or Fluad containing recombinant nucleoprotein. Spiking the vaccine with the PR8 strain-specific nucleoprotein allowed us to track CD8 (NP366-372) and CD4 (NP311-325) epitope-specific responses. To assess immunogenicity, we immunized groups of naive young or aged C57BL/6J mice with a prime-boost regimen: a vaccine on day 0 and a single boost on day 28. Seven days after the boost vaccine, we measured vaccine-specific effector T cell responses in the spleen using IFNγ ELISPOT assays. When the ELISPOT assay was stimulated with the HA antigens present in Fluzone, mice vaccinated with R-DOTAP-adjuvanted vaccines had significantly higher numbers of vaccine-specific T cells than those in the unadjuvanted or MF59-adjuvanted groups, as previously shown (Fig. 2). Thus, the T cell stimulatory properties of R-DOTAP observed in BALB/c mice were recapitulated in C57BL/6 mice. Importantly, R-DOTAP greatly enhanced the NP response of these NP spiked vaccines (Fig 2B–2D). This enhancement was observed for both CD4 (Fig. 2C) and CD8 T cell epitopes (Fig. 2D). In contrast, NP-specific T cell responses to the NP-spiked Fluad vaccine did not differ significantly from the unadjuvanted controls. In aged mice, we observed a similar trend (Fig. 2E–2H), with mice immunized with R-DOTAP-adjuvanted vaccines having higher T cell numbers in the spleen. Even in aged mice, R-DOTAP-adjuvanted vaccines induced both CD4 and CD8 T cell responses (Fig. 2G–2H), whereas MF59-adjuvanted vaccines elicited much weaker responses. These data indicate that R-DOTAP-adjuvanted vaccines effectively prime both CD4 and CD8 T cell responses and can induce superior effector and memory T cell responses in both young and aged mice compared to unadjuvanted and MF59-adjuvanted vaccines.

**Figure 2:**
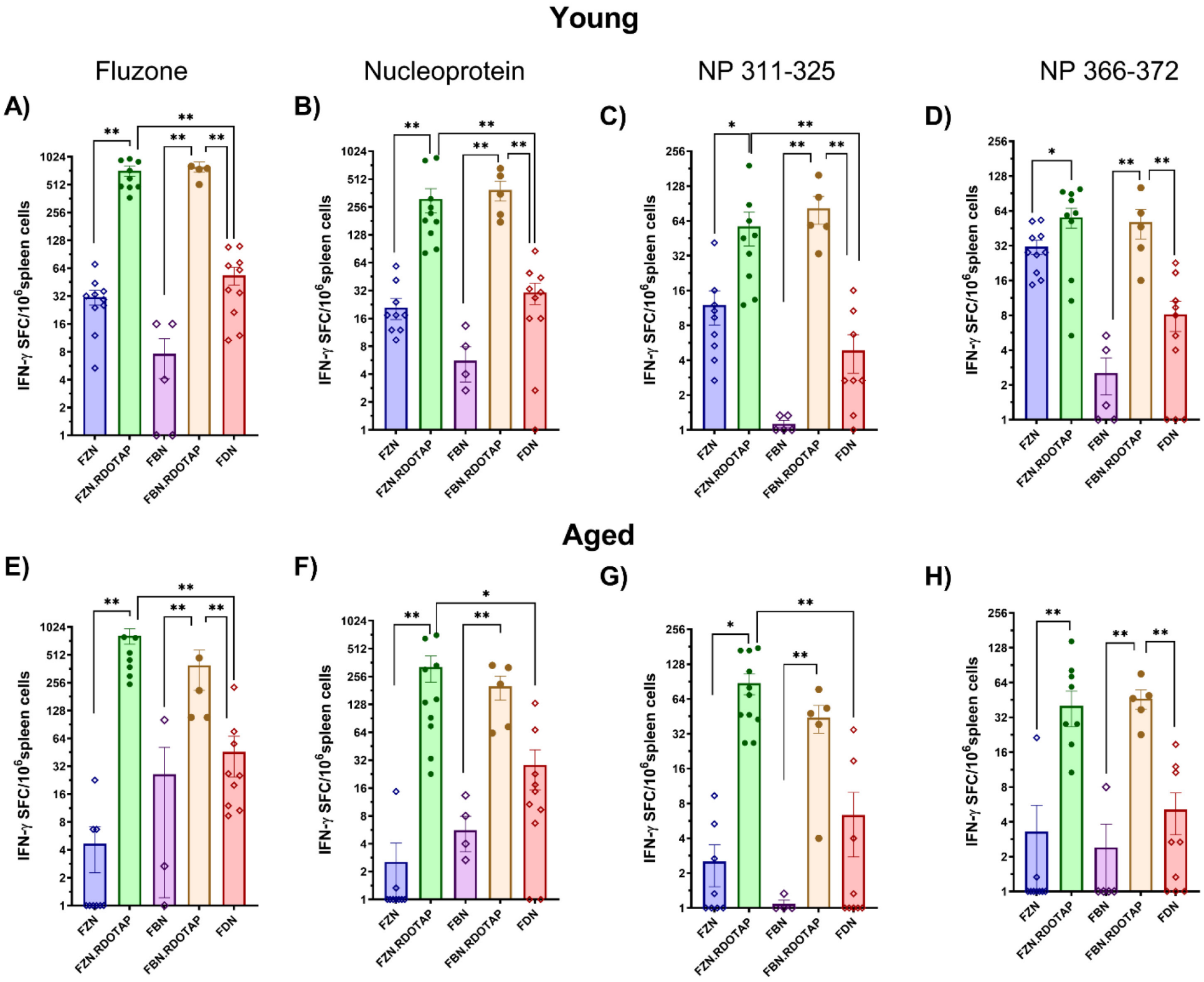
R-DOTAP adjuvanted Influenza vaccines can enhance both CD8 and CD4 T cell responses to vaccine antigens in young and aged mice. Groups of young (A-D) or aged (E-H) C57BL/6J mice (n=5-10) were vaccinated intramuscularly (50μl/dose) with indicated vaccine formulations on day 0 and day 28. To measure vaccine-specific T cell effector responses, splenocytes isolated 7 days after the first boost were stimulated for 18-24 hr with protein antigens (5μg/ml) in the Fluzone vaccine (season 24-25) (A, E) or recombinant NP protein (B, F), or PR8 NP derived CD4 epitope (NP311-325) (C, G), or CD8 epitope (NP366-372) (D, H) and IFNγ producing spot forming cells (SFC) were measured using ELISPOT Assay. The data represent multiple repeated experiments with similar results. Statistical significance between groups was estimated using the Kruskal-Wallis test and uncorrected Dunn’s test to compare groups. ** p<0.001; * p<0.05 indicates statistically significant differences between groups.

### R-DOTAP-adjuvanted vaccines are efficient at priming naïve T cells

With respect to influenza, most individuals are either pre-exposed to influenza infections or have received influenza vaccines and thus will have established pre-immunity to influenza antigens and primed T cells that can cross-react with antigens from similar influenza strains. To model this scenario and assess the efficacy of R-DOTAP-adjuvanted vaccines in this setting, we pre-exposed young B6 mice to a low dose of A/Puerto Rico/8/1934 H1N1 (PR8) virus and allowed them to recover from the challenge. After 35 days, groups of pre-immune mice were given a single dose of NP-spiked Fluzone or Fluad mixed with sucrose or R-DOTAP adjuvant. In pre-immune mice, strong NP-specific T cell responses occurred even without vaccination, largely driven by the CD8 epitope (Fig. 3A–3C). However, a single dose of the influenza vaccine further boosted T cell responses to nucleoprotein antigens. As expected, T cell responses induced by adjuvanted vaccines were higher in magnitude than those induced by non-adjuvanted vaccines. But in contrast with our earlier results in naïve mice, T cell responses induced by MF59-adjuvanted vaccines for nucleoprotein antigens were comparable to those induced by R-DOTAP-adjuvanted vaccines (Fig. 3A-C). Both vaccines boosted CD4 and CD8 T-cell responses induced by PR8 virus infection, indicating that MF59 and R-DOTAP equally enhanced pre-existing T-cell immunity. To measure T cell cross-reactivity, spleen cells were stimulated with Fluzone (24-25 season) (Figure 3D), which contains hemagglutinin antigens from a different H1N1 strain, A/Victoria/4897/2022 IVR-238. We saw robust T cell responses, indicating significant cross-reactivity at the T cell level between PR8 HA and the HA antigens in the vaccine formulation. However, when spleen cells were stimulated with H3N2-derived HA (A/Thailand/8/2022), which is present only in the vaccine and not the PR8 virus used for infection, we observed only the R-DOTAP-adjuvanted vaccine, but not the MF59-adjuvanted or unadjuvanted vaccine, to induce H3N2-HA-specific T cell responses after a single vaccination. Together, these results indicate that both MF59 and R-DOTAP are effective adjuvants for boosting pre-existing T cell responses. But R-DOTAP is superior in priming T cell responses in naïve hosts. To determine if vaccine induced T cell priming by R-DOTAP adjuvanted vaccines also results in stronger MF59 adjuvant induced T cell responses, we primed groups of naïve young mice with R-DOTAP- or MF59-adjuvanted vaccines and then changed the boost adjuvant to MF59 or R-DOTAP respectively on D28, and measured T cell effector responses in the spleen 7 days after the booster dose (Fig.4). Concurring with the results observed in the pre-immune mice, we saw that groups primed with R-DOTAP-adjuvanted vaccine (FZN.R), showed comparable T cell responses (Fig.4A–4B) when the booster is switched indicating that Fluad can boost the T cell responses primed by R-DOTAP, but Fluad as the prime and boost vaccine is weak in inducing T cell immunity. When we compared groups primed with Fluad (FDN) and boosted with R-DOTAP-adjuvanted vaccines, we saw no difference in T cell numbers compared with groups that received FDN for both the prime and boost responses. Analysis of response to individual T cell epitopes (4C-D) in the nucleoprotein showed decreased boosting effects of Fluad on both CD4 and CD8 T cell responses. In contrast, the R-DOTAP booster (4D) generated a very strong CD8 T cell response and had minimal effect on boosting CD4 T cell responses. These results confirm our findings that R-DOTAP efficiently primes naïve T cell responses, while both R-DOTAP and MF59-adjuvanted vaccines can boost pre-existing T cell immunity.

**Figure 3:**
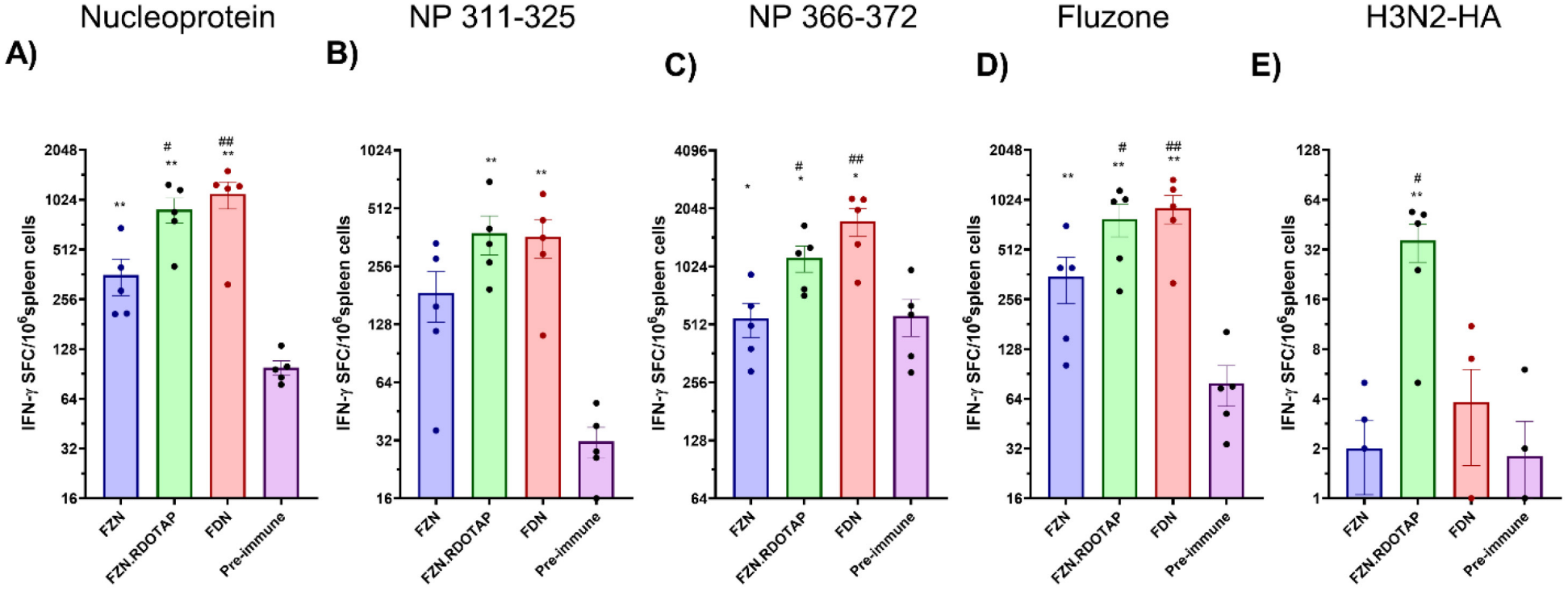
Both R-DOTAP-adjuvanted and Fluad-adjuvanted influenza vaccines are comparable in boosting pre-existing immune responses established through viral exposure. Young C57BL/6J mice were intranasally exposed to a low dose of PR8 virus and allowed to fully recover from the infection. Groups of PR8-exposed mice (n=5) were vaccinated intramuscularly (50 μl/dose) with a single dose of the indicated vaccine formulations on day 35. To measure vaccine-specific T cell effector responses, splenocytes isolated 7 days after vaccination were stimulated for 18-24 hr with recombinant PR8 nucleoprotein NP (A), or PR8 NP derived CD4 epitope (NP311-325) (B), or CD8 epitopes (NP366-372) (C) or protein antigens (5μg/ml) in the Fluzone vaccine (season 24-25) (D) or recombinant H3N2-HA protein (E) and IFNγ producing spot forming cells (SFC) measured using ELISPOT Assay. The data are representative of multiple repeated experiments with similar results. Statistical significance between groups was estimated using Kruskal-Wallis test and uncorrected Dunn’s test to compare groups. ** p<0.001; * p<0.05 indicate statistically significant differences compared to the unadjuvanted FZN groups. ## p<0.001; # p<0.05 indicate statistically significant differences compared to pre-immune mice.

**Figure 4:**
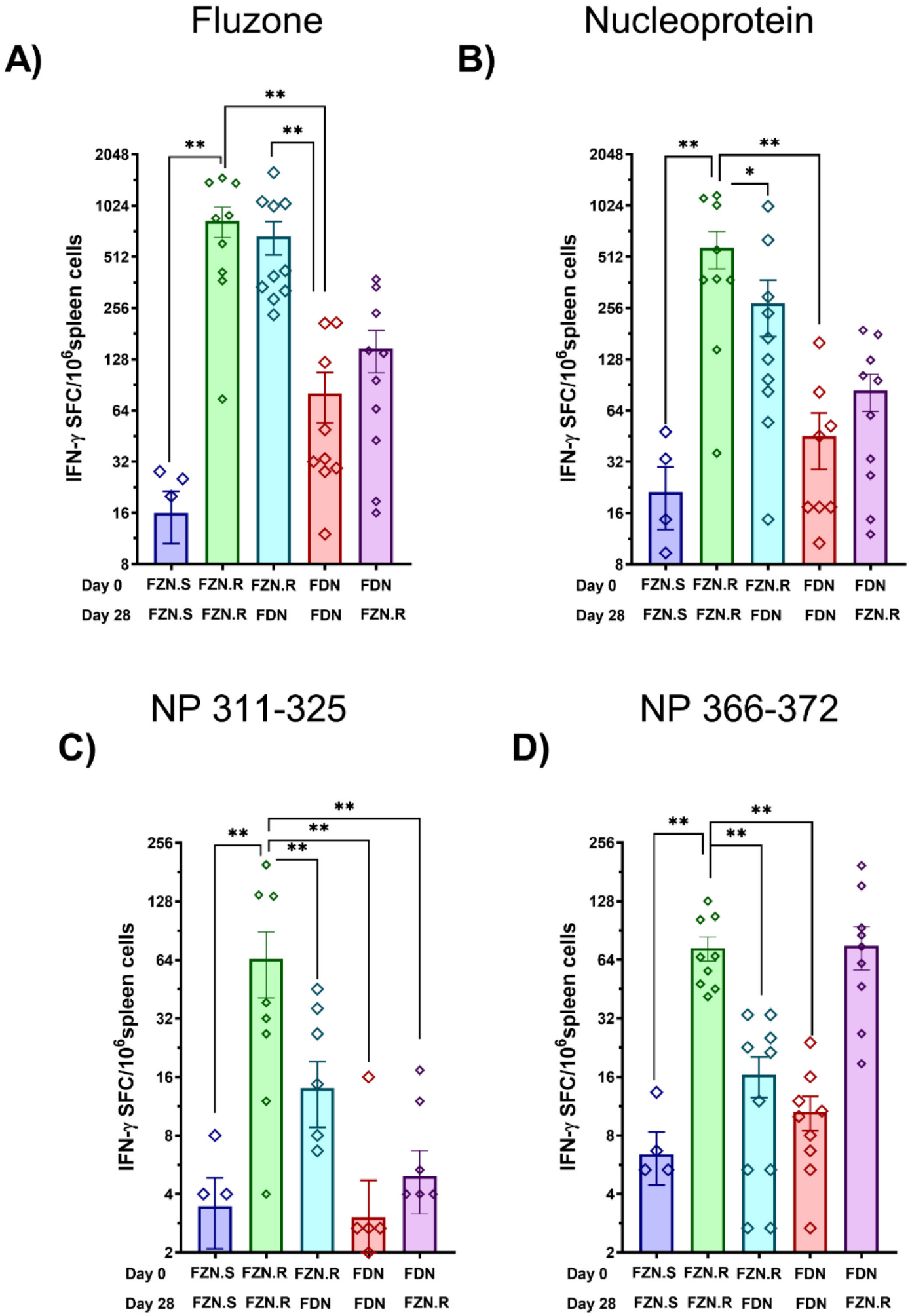
The priming vaccine determines the magnitude of effector responses. Groups of young C57BL/6J mice (n=5) were vaccinated intramuscularly (50μl/dose) with the indicated prime vaccine on day 0 and the indicated booster vaccine on day 28. To measure vaccine-specific T cell effector responses, splenocytes isolated 7 days after the first boost were stimulated for 18-24 hr with protein antigens (5μg/ml) in the Fluzone vaccine (season 24-25) (A) or recombinant NP protein (B), or PR8 NP derived CD4 epitope (NP311-325) (C), or CD8 epitopes (NP366-372) (D) and IFNγ producing spot forming cells (SFC) measured using ELISPOT Assay. The data are representative of multiple repeated experiments with similar results. Statistical significance between groups was estimated using one-way ANOVA and Fisher’s LSD test to compare groups. ** p<0.001; * p<0.05 indicates statistically significant differences between groups.

In prior experiments, we used vaccine-specific IFNγ -producing spot forming cells (SFC) in the spleen to measure vaccine-specific responses. Early studies have demonstrated that Squalene-based adjuvants are Th2-biased [21]. Therefore, the Fluad vaccine may induce IL-4-secreting T cells rather than IFNγ -producing cells. To evaluate this, we stimulated spleen cells from vaccinated mice with an antigen cocktail containing Fluzone-derived antigens, nucleoprotein, and CD4 T-cell epitopes in nucleoprotein, as detailed in the methods, and assessed cytokine production by intracellular cytokine staining. Figure 5A shows representative gating for identifying cytokine-producing CD44hi T cells. Consistent with our ELISPOT observations, R-DOTAP-adjuvanted vaccines showed a significant increase in vaccine-specific IFNγ-producing T cells compared with Fluad or unadjuvanted vaccines in both young (Fig. 5B) and aged mice (Fig. 5C). Among CD4 T cell subsets, R-DOTAP-adjuvanted groups had more vaccine-specific T cells producing IFNγ, TNFα, or IL2 than Fluad in both young and aged mice. We also saw increased IL-4 or IL-17-producing cells in R-DOTAP-adjuvanted groups in young mice. In young mice, Fluad-adjuvanted groups had more IL-4-producing cells than IFNγ- or IL-17-producing cells, indicating a Th2 bias (Fig. 5B), whereas R-DOTAP-adjuvanted groups were dominated by IFNγ-, TNFα-, and IL-2-producing cells, indicating a Th1 bias. We also observed significantly more IL-17-producing T cells in R-DOTAP-adjuvanted groups than in Fluad in young mice. We next assessed the polyfunctionality of vaccine-specific CD4 T cells in each vaccine group and compared it with the PMA/ionomycin-stimulated control. We observed that R-DOTAP-adjuvanted vaccines showed a significant number of polyfunctional T cells producing two or more cytokines in both young (5D) and aged (5E). In contrast, we saw very few polyfunctional T cells in MF-59-adjuvanted or unadjuvanted Fluzone groups. These studies are consistent with our earlier work, indicating that R-DOTAP-adjuvanted vaccines are superior at generating polyfunctional T cells compared with squalene-based adjuvants.

**Figure 5:**
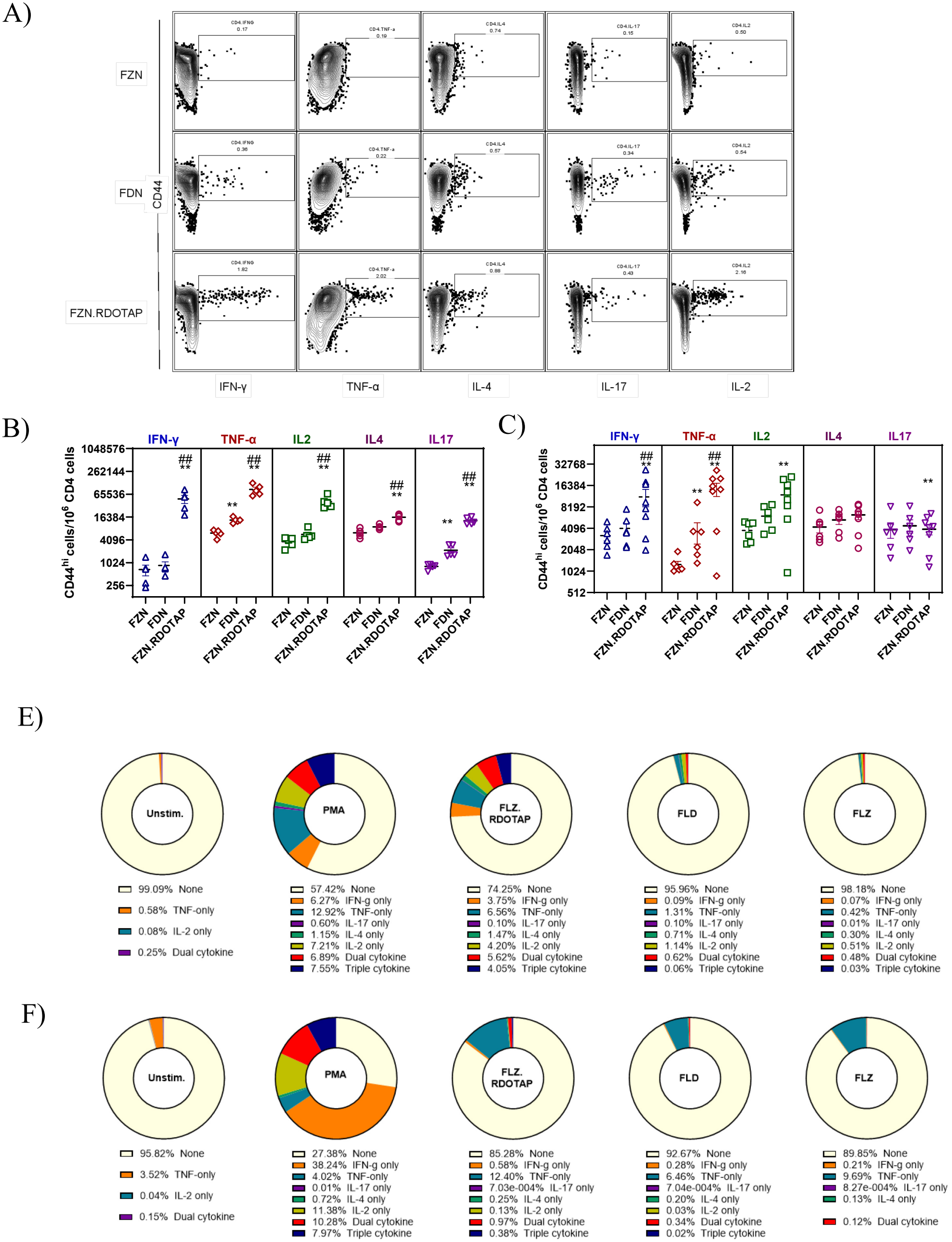
Mice vaccinated with R-DOTAP-adjuvanted formulations showed a significant increase in polyfunctional T cells. Groups of young C57BL/6J mice (n=5) were vaccinated intramuscularly (50μl/dose) with indicated vaccine formulations on day 0 and day 28. To measure vaccine-specific polyfunctional T cells, splenocytes isolated 7 days after the final boost were thawed and stimulated for 9 hr with an antigen cocktail containing protein antigens (5μg/ml) in the Fluzone vaccine (season 24-25) plus recombinant NP protein, PR8 NP derived CD4 epitope (NP311-325), and CD8 epitopes (NP366-372) in media containing protein transport inhibitors. T cell ability to produce different cytokines in response to antigen stimulation was measured using intracellular cytokine staining assays and flow cytometry. A) Gating strategy to identify cytokine-producing cells. B-C) Data represent cytokine production by young(B) or aged (C) mice following stimulation. Polyfunctional CD4+ T cells in vaccinated young (D) or Aged (E) groups and representative unstimulated and PMA/Ionomycin (PMA) stimulated cells. The data represent multiple repeated experiments with similar results. Statistical significance between groups was estimated using the Kruskal-Wallis test and uncorrected Dunn’s test to compare groups. ** p<0.001; * p<0.05 indicate statistically significant differences compared to the unadjuvanted FZN groups. ## p<0.001, & # p<0.05 represent statistically significant differences compared to Fluad.

We next explored possible mechanisms that could contribute to higher T cell numbers in R-DOTAP-adjuvanted vaccines compared with MF59-adjuvanted vaccines. In earlier studies, we showed that the T cell-stimulating capacity of R-DOTAP-adjuvanted peptide vaccines requires type I IFN signaling. During T cell priming, type I IFNs act as a “signal 3 cytokine” and are known to enhance T cell expansion and survival [27, 28], which could contribute to increased T cell numbers with R-DOTAP-adjuvanted treatments. To assess how type I IFN influences T cell and antibody responses to more complex multi-protein vaccines like Fluzone adjuvanted with R-DOTAP, we immunized WT or IFNAR-/- mice with a prime-boost regimen and assessed vaccine immunogenicity 7 days after the final boost. As shown in Figure 6, we observed a complete loss of R-DOTAP adjuvant activity in IFNAR-knockout mice. We observed this loss of adjuvant activity in both CD4 and CD8 T cell responses. Interestingly, we did not observe any difference in R-DOTAP-mediated antibody responses (Figure 6B) between B6 and IFNAR KO mice. These studies demonstrate that the CD4 and CD8 T cell stimulatory activity of an R-DOTAP-adjuvanted multi-subunit, protein-based vaccine requires a type I interferon signal.

**Figure 6:**
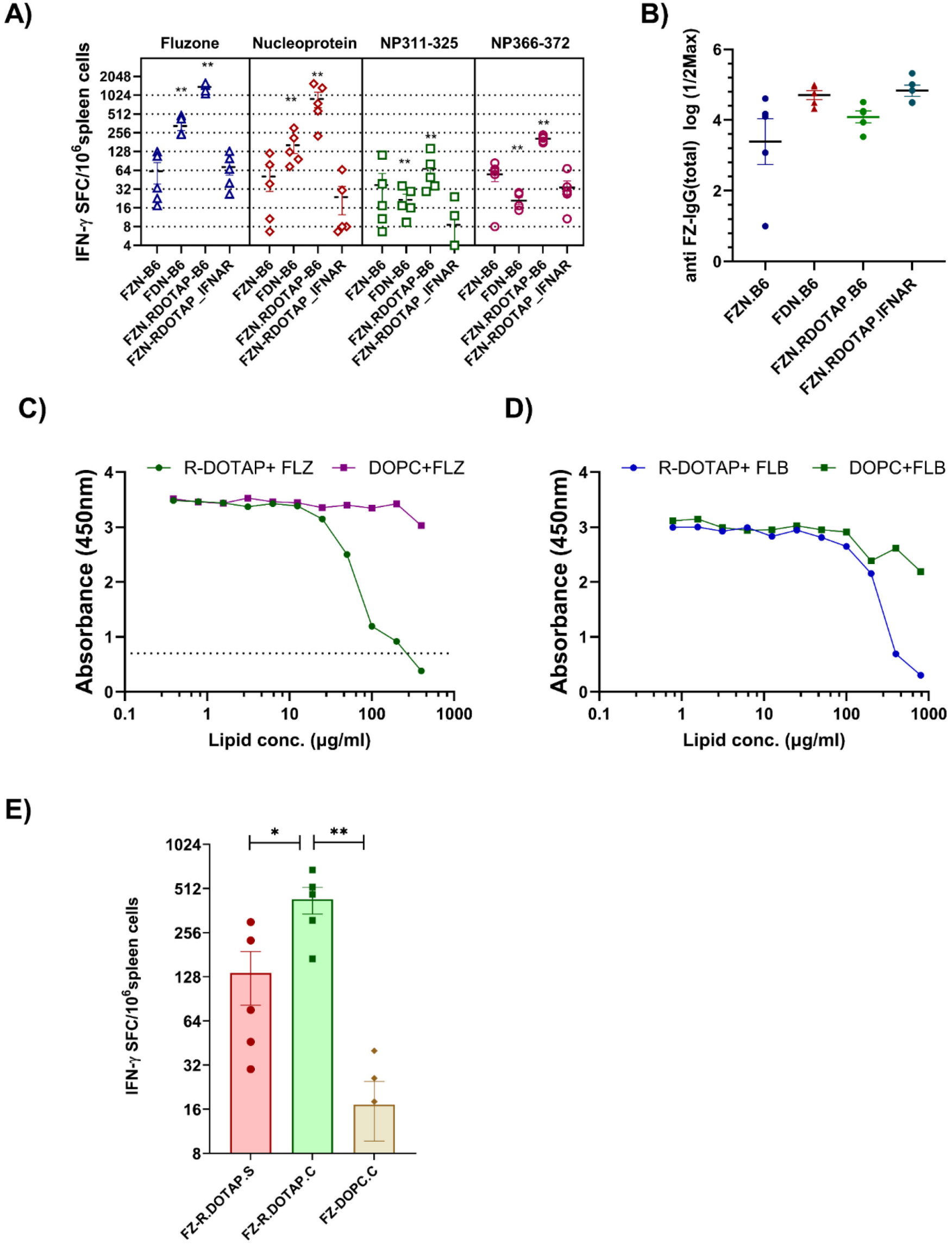
R-DOTAP-mediated adjuvant effects on T cells require type I interferon signaling. Groups of young C57BL/6J mice (B6) or IFNAR (n=5) were vaccinated intramuscularly (50μl/dose) with the indicated vaccine formulations on day 0 and day 28. A) To measure vaccine-specific T cell effector responses, splenocytes isolated 7 days after vaccination were stimulated for 18-24 hr with protein antigens (5μg/ml) in the Fluzone vaccine (season 24-25) or recombinant NP protein, or PR8 NP derived CD4 epitope (NP311-325), or CD8 epitopes (NP366-372) and IFNγ producing cells in each well, represented as spot forming cells (SFC), measured using ELISPOT Assay. B) To measure vaccine-specific antibody titers, expressed as 1/IC50 titers, serum was collected on day 35 after the first dose and assayed for total IgG specific to hemagglutinins in the Fluzone vaccine by ELISA. The data represent multiple repeated experiments with similar results. C, D; Antigen binding to lipid was measured by quantifying unbound antigen in the filtrate using ELISA, as detailed in the methods. E) Groups of young C57/BL6 mice were vaccinated intramuscularly (50μl/dose) with the indicated (FLZ.R-DOTAP-S; Fluzone and R-DOTAP time-separated, FLZ.R-DOTAP.C; R-DOTAP mixed with Fluzone at the time of injection, FLZ.DOPC; DOPC mixed with Fluzone at the time of injection) vaccine formulations on day 0 and day 7. Splenocytes isolated 7 days after the final boost were stimulated for 18-24 hr with protein antigens (5 μg/ml) from the Fluzone vaccine (season 24-25), and IFNγ -producing spot forming cells (SFC) were measured using an ELISPOT Assay. Statistical significance between groups was assessed using the Kruskal-Wallis test and uncorrected Dunn’s test to compare groups. ** p<0.001; * p<0.05 indicate statistically significant differences compared to the unadjuvanted FZN groups.

Antigen interaction with R-DOTAP can influence antigen uptake by antigen-presenting cells and efficient presentation for T cell priming. To assess antigen binding to lipid nanoparticles, we mixed Fluzone or Flublok with cationic R-DOTAP or neutral DOPC nanoparticles and incubated for 10 min to allow antigen to interact with the nanoparticles. We then filtered the vaccine formulation through 300K Nanosep filters that retain nanoparticles and antigen bound to nanoparticles but allow unbound proteins to pass through. We quantified unbound antigen in the filtrate to assess R-DOTAP-antigen interactions. In this assay, we observed no antigen binding to the neutral lipid DOPC (Fig. 6C-D), as indicated by high absorbance in the wells. In contrast, R-DOTAP nanoparticles bound the protein antigens efficiently, and we observed very little absorbance in wells with lipid concentrations above 100 ug/ml. We next tested whether protein interaction with nanoparticles influences formulation bioactivity using two approaches. First, we temporally separated the antigen and adjuvant by immunizing mice with Fluzone first and then injecting R-DOTAP nanoparticles alone after 2 hr. In this situation, there was no opportunity for the antigen to bind to the R-DOTAP prior to vaccination. For comparison, Fluzone was mixed with R-DOTAP for 10 min prior to vaccination to allow binding as shown in Fig 6E. Each mouse received two doses delivered on day 0 and day 7, and vaccine-specific T cell responses were measured on day 14 using ELISPOT assays. As previously shown, mixing Fluzone and R-DOTAP prior to vaccination to allow binding produced robust T cell responses to Fluzone antigens. However, when binding was prevented by separating the Fluzone and R-DOTAP injections by 2 hr, significantly reduced T cell responses were observed. In a second approach, Fluzone was mixed with the neutral lipid DOPC, which did not result in significant binding, as shown in Fig. 6E. In this case, there was complete elimination of the T cell responses. Both approaches indicate that binding between Fluzone and RDOPAP is a necessary prerequisite for robust T cell responses following vaccination.

## Discussion

Enhancing T cell responses to seasonal influenza vaccines can increase vaccine cross-reactivity and provide better protection against drift variants that escape neutralizing antibodies. In this study, we evaluated whether R-DOTAP nanoparticles can enhance T cell responses induced by the commercial unadjuvanted influenza vaccines Fluzone and Flublok. Our study demonstrated that R-DOTAP is highly potent at inducing T cell responses to antigens present in Fluzone and Flublok, without compromising antibody-mediated immune responses. Furthermore, this study showed that R-DOTAP-adjuvanted vaccines elicited stronger T-cell responses than the MF59-adjuvanted influenza vaccine Fluad.

The use of adjuvants to enhance immune responses to protein antigens is not novel, and we have demonstrated in earlier studies that R-DOTAP is a potent inducer of CD8 and CD4 T cell responses to recombinant proteins. However, this study highlights several important attributes of R-DOTAP that can be valuable in vaccine development. Age is a significant risk factor for influenza infection, and older adults (>65 years) are more vulnerable to infection [9, 10] and have lower vaccine efficacy, mainly due to immunosenescence [11, 29, 30]. To compensate for these differences, influenza protein subunit vaccines recommended for older adults contain a higher antigen dose or adjuvants. Although these strategies enhance neutralizing antibody responses, they do not generate strong T cell responses. In our studies, Fluad, an MF59-adjuvanted influenza vaccine recommended for older adults, increased antibody titers but did not enhance T cell responses in naïve young or naïve aged mice. In contrast, R-DOTAP-adjuvanted vaccines elicited strong CD4 and CD8 T-cell effector and memory responses in both young and aged mice. Interestingly, both Fluad and R-DOTAP-adjuvanted vaccines enhanced T-cell responses to a similar magnitude in mice with pre-existing T-cell memory. Priming naïve T cells requires efficient antigen presentation, co-stimulation, and cytokines to help establish long-term memory cells. In contrast, reactivating memory T cells requires only antigen presentation. Our study shows that adjuvants differ in their ability to perform these two tasks: R-DOTAP efficiently primes naïve T cells and reactivates pre-existing T cells, whereas MF59 is poor at priming naïve T cells but is suitable for boosting pre-existing T cell responses, likely established through prior exposure. These studies suggest that while both MF59 and R-DOTAP can enhance T cell responses to seasonal influenza vaccines, R-DOTAP-like adjuvants would be more important for vaccines against pandemic influenza or other viruses in which preexisting immunity is absent.

In earlier studies, we have demonstrated that R-DOTAP induces type I interferons, which are known to promote T cell survival and T cell memory. In this study, we also demonstrate that R-DOTAP’s ability to elicit a T cell effector response to Fluzone is lost in IFNAR-/- mice, implying an essential role for type I interferons in priming T cells and establishing memory. Interestingly, R-DOTAP-mediated antibody responses were not affected by the loss of type I IFN, suggesting that R-DOTAP may use different mechanisms to adjuvant cellular and humoral responses. Previous studies have demonstrated that vaccines containing a racemic mixture of DOTAP as an adjuvant can enhance antibody-mediated responses to protein antigens, but only R-DOTAP has been shown to generate strong T cell responses. Further studies are underway to determine whether structural differences in DOTAP enantiomers or in vaccine formulation play an important role in driving type I interferon responses. For instance, earlier studies formulated DOTAP vaccines in salt-containing buffer, which can influence the nanoparticle’s overall net charge and its ability to interact with protein antigens. The vaccine formulations used in this study are prepared under low-salt conditions, and the final formulations maintain a net positive charge after antigen binding. We saw that minimizing antigen interactions (Fig. 6E) by separating antigen and adjuvant blunted the T cell response elicited by the vaccine, implying that antigen association plays an important role. Similarly, earlier studies demonstrated that high salt concentration in the R-DOTAP vaccine reduced vaccine efficacy [31], implying the importance of formulation characteristics.

Vaccine adjuvants in subunit vaccines are multi-component systems, with each component performing different functions and involving complex manufacturing processes and material-sourcing issues [32, 33]. R-DOTAP, by contrast, is a single-component adjuvant with dual properties: an antigen transporter and a potent immune stimulator for T cell priming. This cationic lipid spontaneously forms 100-200 nm nanoparticles in aqueous solution and can be formulated simply by mixing with a protein antigen. Thus, R-DOTAP can be easily added to existing seasonal influenza vaccines such as Fluzone and Flublok, as well as to recombinant proteins such as nucleoprotein. This adjuvant can also be stockpiled separately from antigen in a “ready-to-mix” formulation with new antigens.

In summary, our study demonstrates that adjuvants differ in their ability to prime T cell responses, and choosing the correct adjuvant is essential for generating optimal T cell responses to vaccine antigens. We show R-DOTAP fits well for this purpose.

## Authors Contributions

M.W. performed experiments, collected data, and wrote the manuscript. S.K.G. conceptualized the study, oversaw the study, planned experiments, analyzed data, and contributed to the manuscript. J.G.W. reviewed the manuscript, contributed to the experiment design and data analysis, and provided technical assistance with the studies.

## Acknowledgements

We recognize the role of team science and wish to acknowledge members who provided technical assistance with the experiments. Allison Sims and Maria Clouse for their technical assistance with the experiments. We also thank members of the Flow Cytometry and Immune Monitoring Core (RRIDSCR_026358), Avdiushko, Margarita G., and Dong Li, for assistance with flow cytometry experiments.

